# Cocaine reduces cue-evoked active avoidance in male mice

**DOI:** 10.64898/2026.12.13.773545

**Authors:** Tiffany Lin, Clementine Blaschke, Angélica Minier-Toribio, Freddyson J. Martínez-Rivera, Kinneret Adelson, Eric J. Nestler, Tamara Markovic

**Author notes:** These authors contributed equally (Tiffany Lin, Clementine Blaschke, Angélica Minier-Toribio). These authors jointly supervised this work and share senior authorship (Eric J. Nestler, Tamara Markovic).

## Abstract

Adaptive behavior requires balancing reward seeking against the avoidance of harm, a balance disrupted in cocaine use disorder (CUD), in which reward seeking can persist despite adverse consequences. Sex differences in this balance, and how cocaine exposure alters previously learned avoidance behavior, remain poorly understood. Here, male and female mice learned platform-mediated avoidance (PMA) of tone-signaled footshock by stepping onto a platform that prevented access to a saccharin-reinforced lever. Drug-naïve males and females differed in conditioned avoidance extinction, revealing baseline sex differences in the persistence of avoidance behavior. After conditioning, mice received cocaine or saline for five days, followed by a five-day drug-free interval before tone presentation in the absence of shock. During the first four tone presentations of the initial shock-free session, cocaine-treated mice spent less time on the platform than saline-treated mice, an effect that was more prominent in males than females. Cocaine exposure did not alter approach toward the saccharin-reinforced lever. Cocaine also increased the proportion of nucleus accumbens nuclei expressing *Fosb* mRNA, again with a more prominent effect in males than females. Together, these findings identify sex differences in baseline avoidance extinction and show that post-conditioning cocaine exposure causes reduced cue-evoked avoidance that associates with a sustained increase in *Fosb* expression, without detectably altering reward-directed approach behavior per se.

**Significance Statement:** Substance use disorders are characterized by persistent reward seeking despite adverse consequences, suggesting a disruption in the balance between reward pursuit and harm avoidance. However, whether cocaine exposure alters avoidance responses established before drug exposure remains poorly understood. Here, we show that cocaine exposure after avoidance conditioning, followed by a brief withdrawal period, reduced tone-evoked platform occupancy during the first shock-free session. The within-sex comparison was significant in males but not females. Cocaine exposure did not detectably alter reward-directed approach. By focusing on early responses to a conditioned threat cue during the first shock-free session following a brief period of abstinence, our study examines the expression of an established avoidance response while recognizing that unreinforced tone presentations can initiate extinction learning. We further identify sex differences in baseline avoidance extinction and cocaine-associated changes in *Fosb* expression in the nucleus accumbens. These findings underscore the importance of considering sex and baseline differences in learned avoidance when investigating how cocaine exposure alters responses to conditioned threats.

## Introduction

Cocaine use disorder (CUD) is a chronic, relapsing condition characterized by persistent drug seeking despite adverse consequences, reflecting a disruption in the ability to balance reward pursuit against potential harm [1]. CUD affects approximately 4.8 million people worldwide [2], yet no pharmacotherapy is currently approved for its treatment, and recent clinical trials of candidate treatments have not demonstrated clinically meaningful efficacy [3,4].

Human and animal studies indicate that cocaine exposure alters behavioral decisions involving reward pursuit and threat avoidance. Individuals with cocaine dependence show reduced avoidance responses to cues signaling potential shock despite successfully acquiring conditioned fear to those cues [5]. In rodents, repeated cocaine exposure enhances cue-elicited food seeking [6], increases preference for larger rewards despite associated shock risk [7,8], and reduces sensitivity to changes in reward value and contingency reversal [9,10]. Cocaine exposure before conditioning also alters behavioral responses to cues associated with reward and threat [11], and cocaine-preexposed rats acquire runway avoidance responses but perform them more slowly during subsequent testing [12]. Importantly, in nearly all of these studies, cocaine exposure preceded behavioral conditioning, leaving open whether cocaine can also alter the expression of an avoidance response that has already been learned. Specifically, it remains unknown whether subsequent cocaine exposure changes the expression of an established avoidance response when avoiding a conditioned threat comes at the expense of obtaining an available nondrug reward.

Platform-mediated avoidance (PMA) provides a behavioral paradigm to investigate the competition between reward seeking and threat avoidance within the same environment and across the same trials [13]. In this task, rodents can avoid tone-signaled footshock by stepping onto an elevated platform; however, platform occupancy prevents access to a lever that delivers saccharin, creating a conflict between avoiding a conditioned threat and pursuing an appetitive reward. Importantly, platform occupancy does not terminate the tone or prevent shock delivery, and avoidance does not require entering a previously punished location. Although freezing can occur during threat presentation, it does not prevent the execution of the learned platform response, allowing avoidance behavior to be distinguished from conditioned fear [14]. Furthermore, animals can continue to express platform avoidance when the tone is subsequently presented without shock, demonstrating persistence of the learned avoidance response even in the absence of the aversive outcome [15]. Thus, PMA provides complementary behavioral measures of avoidance (platform occupancy), appetitive approach (saccharin-reinforced lever pressing), and conditioned fear (freezing), enabling the assessment of how these competing behavioral responses are expressed.

The nucleus accumbens (NAc) is a central component of the circuitry regulating motivated behavior and contributes to both reward seeking and avoidance, particularly when cues signaling reward and threat compete for behavioral control [16–19]. NAc dopamine signaling has been implicated in selecting between appetitive and defensive responses [20,21], while ventral striatal inactivation reduces tone-evoked platform occupancy in rats [13]. At the molecular level, repeated cocaine exposure induces the accumulation of ΔFOSB, a stable *Fosb*-derived transcription factor, in striatal neurons, with prominent induction in dopamine D1 receptor-expressing medium spiny neurons (MSNs) [22,23]. ΔFOSB accumulates following repeated drug exposure and can persist for weeks, potentially contributing to lasting adaptations in neuronal function and behavior [24,25]. Moreover, D1- and D2-receptor-expressing MSNs contribute to the regulation of motivated behavior and associative learning, with D2-MSN activity specifically implicated in behavioral inhibition and the modulation of motivational drive [26,27]. However, whether cocaine-associated changes in *Fosb* expression within these distinct MSN populations accompany alterations in the expression of avoidance and reward-seeking behaviors remains unknown.

Sex is another important consideration in understanding the expression of competing appetitive and defensive behaviors. Previous studies have reported sex differences in PMA, with male mice showing greater acquisition of platform-mediated avoidance than females, whereas females exhibit more persistent avoidance following extinction [28]. However, this modified PMA task did not incorporate an explicit appetitive component, limiting the ability to examine how sex influences the competition between reward seeking and avoidance. Therefore, we first characterized the acquisition and extinction of avoidance, reward seeking, and conditioned fear in drug-naïve male and female mice using the conflict-based PMA first developed in rats [13]. Both sexes acquired robust platform-mediated avoidance behavior, but females exhibited greater persistence of avoidance during extinction sessions, despite comparable conditioned freezing, revealing sex-dependent differences in the expression of competing appetitive and defensive behaviors.

Next, we used this paradigm to investigate whether cocaine exposure following avoidance conditioning alters the expression of an already-established avoidance response. Following conditioning, mice received repeated cocaine or saline injections and were subsequently tested, after a brief period of withdrawal, in the absence of footshock. We focused on the first shock-free session to determine whether cocaine exposure changes the expression of previously learned avoidance in response to a conditioned threat cue, without introducing additional shock exposure or new threat-related learning during testing. Cocaine exposure was associated with reduced tone-evoked platform occupancy, with a significant within-sex comparison in males but not females. Cocaine did not significantly alter saccharin-reinforced lever pressing or conditioned freezing in either sex. To investigate potential molecular correlates of these behavioral findings, we used RNAscope to quantify *Fosb* mRNA expression in the NAc and assess its distribution among *Drd1*- and *Drd2*-expressing cells. Cocaine increased the proportion of *Fosb*-positive nuclei, with a significant within-sex comparison in males but not females. Cocaine did not significantly alter the relative representation of *Drd1*- or *Drd2*-expressing cells among *Fosb*-positive cells. Together, these findings identify treatment-associated changes in avoidance behavior and NAc *Fosb* expression, alongside baseline sex differences in avoidance extinction.

## Materials and Methods

### Animals and experimental design

Male and female C57BL/6J mice (The Jackson Laboratory) were at least 8 weeks old at the start of lever pressing training and weighed 18–30 g. Mice were housed at 22 ± 2°C and 50 ± 10% relative humidity under a 12 h light/dark cycle (lights on at 07:00). All behavioral testing was conducted during the light phase. Food was available ad libitum. Beginning 2 days before lever training, water was restricted to 2.5 ml per mouse per day, and body weight was monitored throughout the training period. All procedures were approved by the Institutional Animal Care and Use Committee at Mount Sinai and conducted in accordance with National Institutes of Health guidelines. Mice were randomly assigned to experimental groups after matching on conditioning performance, as described below. Behavioral testing was performed blind to treatment group whenever possible.

### Lever pressing training and platform-mediated avoidance

Mice were trained to press a lever for 0.2% saccharin in operant conditioning chambers (Med Associates). Training progressed from a fixed-ratio 1 (FR1) schedule to variable-interval (VI) schedules of 10, 20, and 30 s. Training lasted 5–7 days, until mice achieved a response rate of at least 10 lever presses/min.

Platform-mediated avoidance conditioning consisted of 10 consecutive days (C1–C10) of nine tone–shock trials per day. Each trial consisted of a 20-s tone (4 kHz, 75 dB), which coterminated with a 2-s footshock (0.4 mA), followed by a 90-s inter-trial interval (ITI). Mice could avoid the footshock by climbing onto a platform located in the corner of the chamber opposite the lever. The lever was inaccessible while mice occupied the platform. Saccharin reinforcement was available throughout conditioning on a VI-30-s schedule.

During extinction, the tone was presented without footshock, while both the platform and lever remained available. Drug-naïve mice underwent four extinction sessions (E1–E4), each consisting of nine tone trials in the absence of shock. Saccharin reinforcement remained available on the VI-30-s schedule.

For cocaine experiments, mice completed conditioning through C10 and were subsequently assigned to one of four groups according to sex and treatment (male saline, male cocaine, female saline, or female cocaine). Groups were matched on conditioning performance at C10 by tone-evoked and ITI platform occupancy (avoidance) and lever pressing (saccharin seeking) response levels.

Following five consecutive days of cocaine or saline injections and a subsequent 5-day drug-free interval, mice were exposed to a 4-tone test under extinction shock-free conditions.

Lever presses and magazine entries were recorded using Med-PC IV software (version 4.2; Med Associates). Platform occupancy and freezing were automatically scored using ANY-maze software (versions 7.48 and 7.64; Stoelting).

### Cocaine exposure

Following conditioning day 10 (C10), mice received cocaine hydrochloride (20 mg/kg, intraperitoneally [i.p.]; dissolved at 2 mg/ml in sterile 0.9% saline) or an equivalent volume of sterile 0.9% saline once daily for five consecutive days. Injections were administered in the home cage. Following the final injection, mice remained in their home cages for a 5-day drug-free interval before extinction testing. Food and water were available ad libitum throughout the injection period and the first 3 days of the drug-free interval, after which they were water restricted once again, ahead of the subsequent extinction testing.

### Shock sensitivity

Shock sensitivity was assessed by measuring the current threshold required to elicit a retraction of front paws. Current was initially set at 0.05 mA and increased in 0.05-mA increments every 30 s until each mouse exhibited a retraction response of their front paws, defined as lifting the two front paws off the grid. Measurements were performed after cocaine treatment (the day after the last injections), to assess potential differences in shock sensitivity associated with cocaine exposure.

### RNAscope in the nucleus accumbens

Mice designated for histological analysis were deeply anesthetized and transcardially perfused with 4% paraformaldehyde (PFA) 1 h after the end of the behavioral testing. Brains were postfixed overnight at 4 °C in 4% PFA, cryoprotected in 30% sucrose until they sank, and sectioned coronally at 30 µm using a cryostat. Three sections per animal containing the nucleus accumbens were mounted onto Superfrost Plus microscope slides (Fisher Scientific).

RNA fluorescence in situ hybridization was performed using the RNAscope Multiplex Fluorescent Reagent Kit v2 (Advanced Cell Diagnostics [ACD Bio]) according to the manufacturer’s instructions. Sections were hybridized with probes targeting mouse *Fosb* which recognizes both full-length *Fosb* and its truncated variant *ΔFosb* (catalog no. 539721), *Drd1* (catalog no. 461901), and *Drd2* (catalog no. 406501). The three probes were applied simultaneously and detected using Opal fluorophores 570, 690, and 520, respectively (Akoya Biosciences). Nuclei were counterstained with 4′,6-diamidino-2-phenylindole (DAPI), and sections were coverslipped using ProLong Diamond Antifade Mountant (Molecular Probes). Images were acquired at 40× magnification using a Zeiss LSM 800 confocal microscope.

One image from one hemisphere of each section was analyzed per animal. Image quantification was performed using CellProfiler software (version 4.2.7). DAPI-labeled nuclei were identified as primary objects (diameter, 50–300 pixels) using global three-class Otsu thresholding (threshold smoothing scale, 1.3; correction factor, 0.7) with shape-based declumping. *Fosb*, *Drd1*, and *Drd2* RNA puncta were identified as separate primary objects (diameter, 1–20 pixels) using global three-class Otsu thresholding (threshold smoothing scale, 1.35; correction factor, 0.9) with shape-based declumping. RNA puncta were assigned to individual nuclei based on spatial overlap. A nucleus was classified as positive for an RNA target if it contained one or more puncta.

### Experimental design and statistical analysis

Data are presented as mean ± SEM, with individual data points representing individual mice. Sample sizes are indicated in the figure legends. For conditioning and extinction experiments (Fig. 1), sex differences across conditioning days (C1–C10) and extinction sessions (E1–E4) were assessed using Welch’s unpaired t tests for each day or session. P values were adjusted for multiple comparisons across days or sessions within each measure using the Holm–Šídák method.

**Figure 1.**
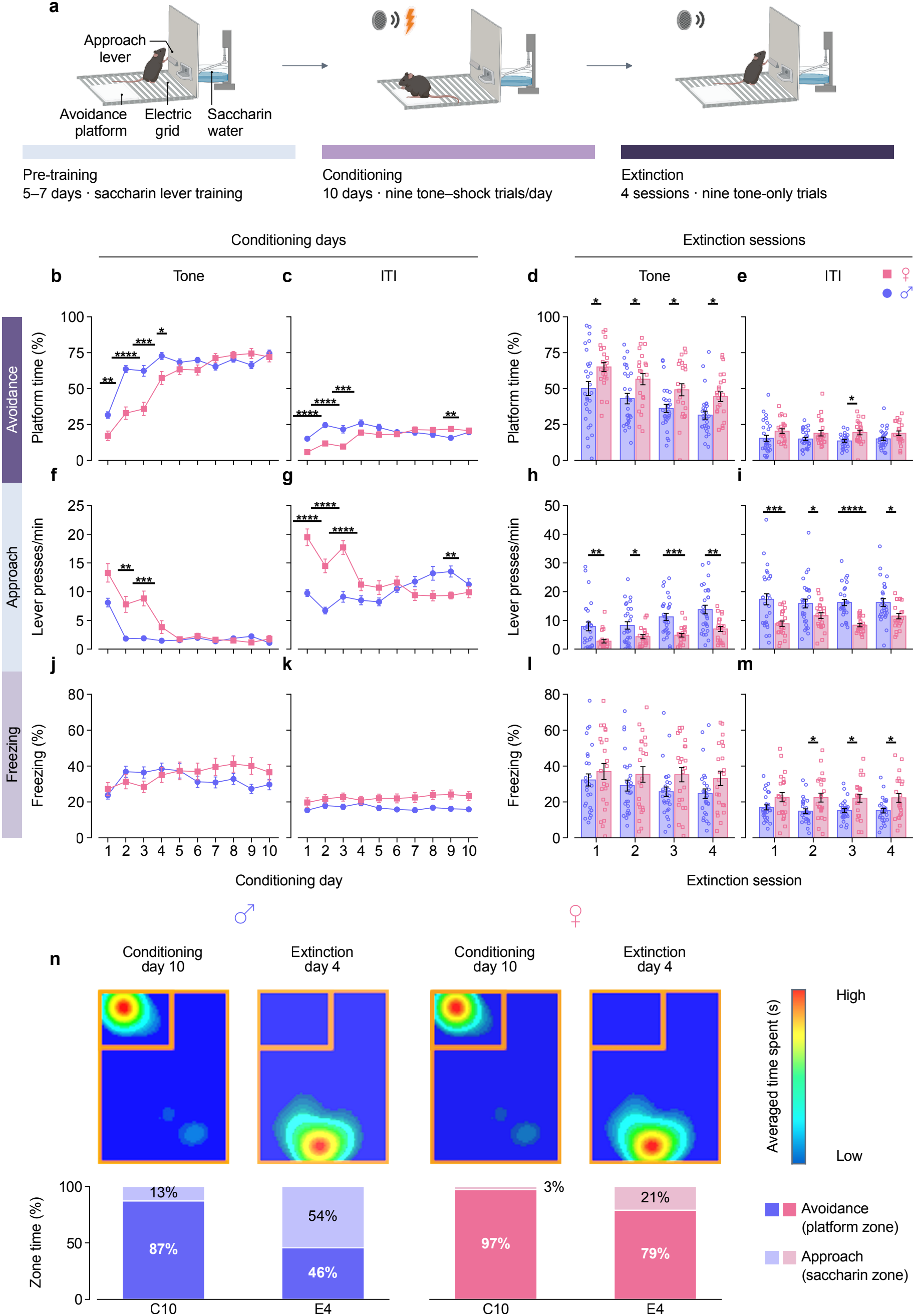
Platform-mediated avoidance, saccharin seeking, and freezing in drug-naïve mice. (a) Experimental timeline. After pre-training, mice received 10 conditioning days (C1–C10) of nine tone–shock trials per day, in which a 20-s tone coterminated with a 2-s footshock. Four extinction sessions (E1–E4) of nine tone-only trials followed, with the platform and lever available. (b, c) Percentage of the tone (b) or the 90-s inter-trial interval (ITI; c) spent on the platform across the 10 conditioning days. (d, e) Percentage of the tone (d) or ITI (e) spent on the platform across the four extinction sessions. (f–i) Lever presses per minute during the tone (f, h) and ITI (g, i), arranged as in b–e. (j–m) Percentage of the tone (j, l) and ITI (k, m) spent freezing, arranged as in b–e. (n) Heat maps of the average time spent at each location in the chamber on C10 and E4 in males (left) and females (right) from the same mice as in b–m, averaged across the whole session (warmer colors indicate more time; the outlined corner marks the platform zone). The bars below show how the combined time in the two zones was divided between the avoidance (platform) zone and the approach (saccharin) zone (the two percentages sum to 100%). Males are shown as blue circles and females as pink squares. Symbols and whiskers in b, c, f, g, j, and k show means ± SEM across mice; bars and whiskers in d, e, h, i, l, and m show means ± SEM, with open symbols for individual mice (n = 23 females, n = 28 males). For panels b–m, males and females were compared on each day or session with Welch’s t tests, and P values were Holm–Šídák-adjusted across the days or sessions of each panel (*P < 0.05, **P < 0.01, ***P < 0.001, ****P < 0.0001).

For experiments examining the effects of cocaine exposure on behavioral measures, including saccharin-reinforced lever pressing, platform-mediated avoidance, and freezing (Figs. 2 and 3), data were analyzed using two-way ANOVA with sex and treatment (saline or cocaine) as between-subject factors. Šídák-corrected post hoc comparisons were used to compare saline- and cocaine-treated mice within each sex.

**Figure 2.**
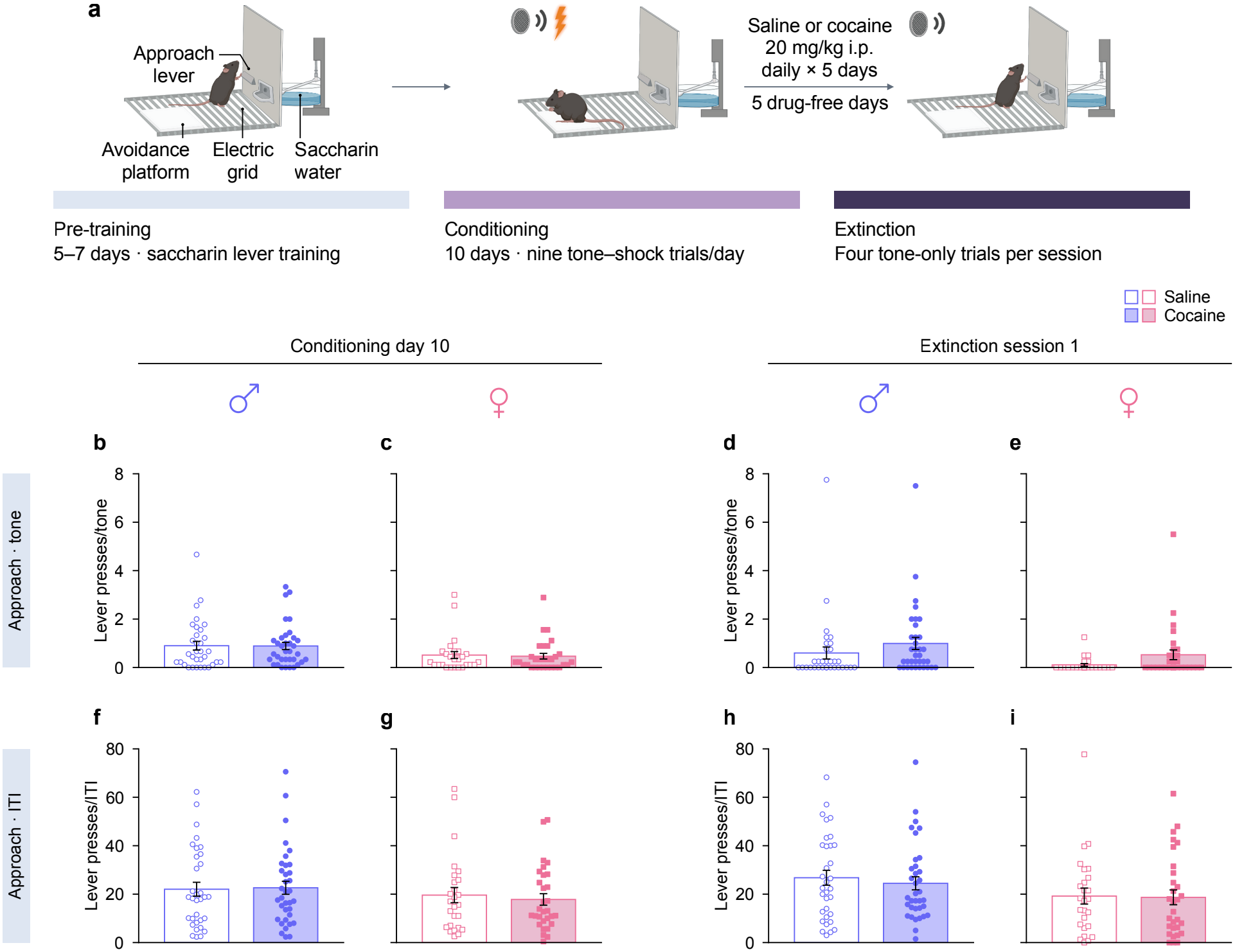
Saccharin seeking (approach) during shock-free trials after cocaine treatment. (a) Experimental timeline. After conditioning day 10 (C10), mice received daily injections of saline or cocaine (20 mg/kg, i.p.) for five days, followed by five drug-free days and shock-free extinction. (b–e) Lever presses per 20-s tone in males (b, d) and females (c, e). At C10 (b, c), presses were averaged across all nine tones, and mice were grouped by subsequent treatment. At the start of the first extinction session (E1; d, e), presses were averaged across the first four tones. (f–i) Lever presses per 90-s ITI at C10 (f, g) and at the start of E1 (h, i), arranged as in b–e. Data are from the same cohorts as in Fig. 3. Sample sizes (saline/cocaine) were 33/35 males and 26/30 females. Open bars and symbols indicate saline, and shaded bars and filled symbols indicate cocaine. Males are shown as blue circles and females as pink squares. Each point represents one mouse. Bars show group means, and error bars indicate ± SEM. Each measure was analyzed by two-way ANOVA (sex × treatment), followed by Šídák-corrected comparisons of saline and cocaine within each sex. Males pressed more than females during the tone at both C10 and early E1 and during the ITI at early E1 (main effects of sex). No measure showed a significant main effect of treatment or a sex × treatment interaction.

**Figure 3.**
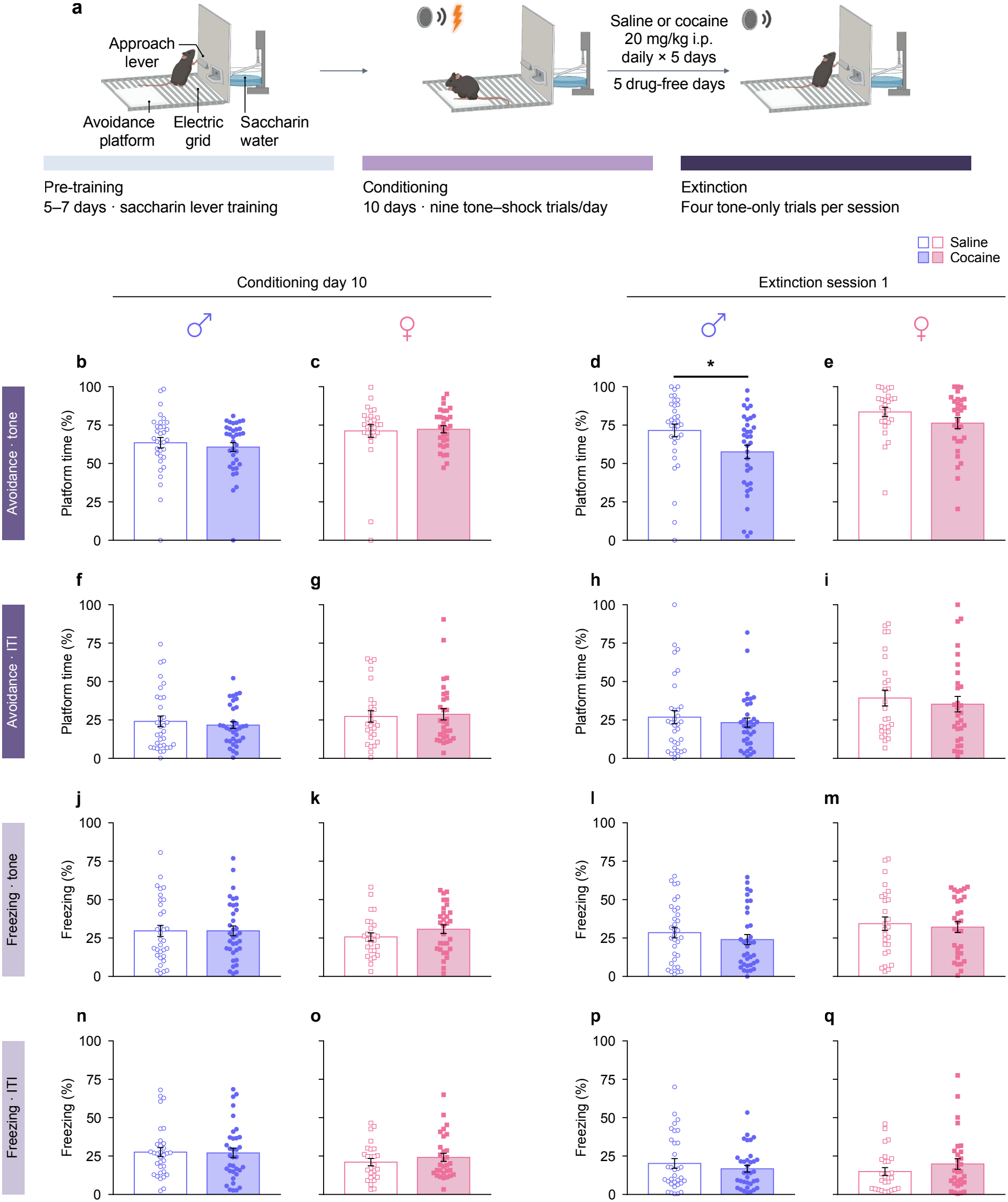
Platform-mediated avoidance and freezing during shock-free trials after cocaine treatment. (a) Experimental timeline, as in Fig. 2a. (b–e) Percentage of the 20-s tone spent on the platform on conditioning day 10 (C10; b, c; mean of nine tones, grouped by subsequent treatment) and at the start of the first extinction session (E1; d, e; mean of the first four tones) in males (b, d) and females (c, e). (f–i) Percentage of the 90-s ITI spent on the platform, arranged as in b–e. (j–m) Percentage of the tone spent freezing, arranged as in b–e. (n–q) Percentage of the ITI spent freezing, arranged as in b–e. Data are from the three cohorts with video tracking combined; sample sizes (saline/cocaine) were 33/35 males and 26/30 females. Open bars and symbols indicate saline, and shaded bars and filled symbols indicate cocaine; males are shown in blue and females in pink. Points represent individual mice, and bars and whiskers show means ± SEM. Each measure was analyzed by two-way ANOVA (sex × treatment) followed by Šídák-corrected comparisons of saline and cocaine within each sex. For tone platform time at E1 (d, e), there was a main effect of treatment (P = 0.006) and of sex (P < 0.001), with no sex × treatment interaction (P = 0.40). Mean platform time was lower in cocaine-treated mice of both sexes (saline vs. cocaine: 71.5% vs. 57.6% in males and 83.5% vs. 76.3% in females; Šídák-adjusted P = 0.020 in males and 0.39 in females). No other effect of treatment and no other sex × treatment interaction was significant. *Šídák-adjusted P < 0.05; comparisons without a mark were not significant.

For shock sensitivity (Fig. 4a), Welch’s unpaired t tests were used to compare treatment groups within each sex. RNAscope data (Fig. 4c–e) were analyzed using two-way ANOVA with sex and treatment as factors, followed by Šídák-corrected post hoc comparisons of saline- and cocaine-treated mice within each sex. The percentage of *Fosb*-positive nuclei and the percentage of *Fosb*-positive cells coexpressing *Drd1* or *Drd2* were analyzed separately. Each animal was treated as an independent experimental unit.

**Figure 4.**
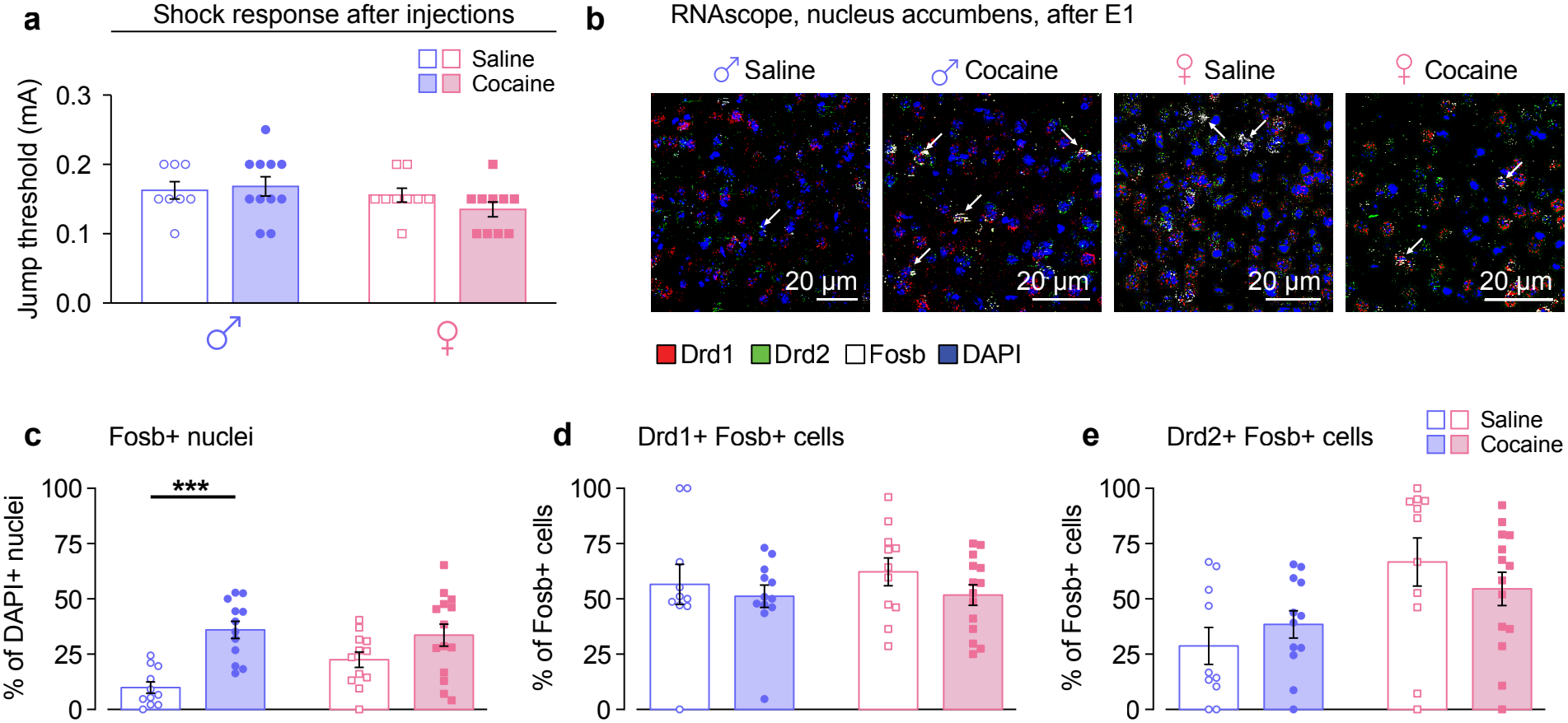
Shock sensitivity and nucleus accumbens *Fosb* mRNA after cocaine exposure. (a) Current that elicited a paw-retraction response after five days of saline or cocaine injections (saline/cocaine: 8/11 males and 9/10 females; no significant difference between saline and cocaine in either sex; Welch’s t tests). (b) Representative RNAscope images of the NAc after the extinction session (E1) from saline- and cocaine-treated animals of each sex (*Drd1*, red; *Drd2*, green; *Fosb*, white; DAPI, blue). Scale bar, 20 µm. Arrows indicate *Fosb* positive cells. (c) Percentage of DAPI-labeled nuclei in the nucleus accumbens that were positive for *Fosb* mRNA (49 mice from two cohorts; saline/cocaine: 11/12 males and 12/14 females). (d, e) Percentage of *Fosb*-positive cells that coexpressed *Drd1* (d) or *Drd2* (e) mRNA (47 mice with a nonzero denominator; one saline-treated mouse of each sex had no Fosb-positive cells). Points show individual mice, and bars and whiskers show means ± SEM. Open bars and symbols indicate saline, and shaded bars and filled symbols indicate cocaine; males are shown in blue and females in pink. RNAscope measures (c–e) were analyzed by two-way ANOVA (sex × treatment) followed by Šídák-corrected comparisons of saline and cocaine within each sex. For *Fosb*-positive nuclei (c), there was a main effect of treatment (P < 0.0001) with no significant sex × treatment interaction (P = 0.07). Cocaine-treated males had a higher percentage of *Fosb*-positive nuclei than saline-treated males (Šídák-adjusted P = 0.0001); the corresponding comparison in females was not significant (Šídák-adjusted P = 0.096). Neither treatment nor the sex × treatment interaction was significant for *Drd1* or *Drd2* coexpression. Across treatment groups, a higher percentage of *Fosb*-positive cells coexpressed *Drd2* in females than in males (main effect of sex, P = 0.003). ***Šídák-adjusted P < 0.001; comparisons without a mark were not significant.

All statistical tests were two-tailed, and statistical significance was set at P < 0.05. Statistical analyses were performed using GraphPad Prism version 10.2.3 (GraphPad Software, Boston, MA, USA).

## Results

### Sex differences in the expression and extinction of platform-mediated avoidance

To test whether male and female mice differ in how they resolve a conflict between avoiding threat and seeking reward, we used a modified platform-mediated avoidance (PMA) task. Naïve mice were first trained to lever-press for saccharin on a variable-interval 30-s (VI-30 s) schedule (5–7 days), and all mice acquired saccharin-seeking behavior before conditioning began. Mice then received 10 days of PMA conditioning, with nine tone–shock pairings per day. Stepping onto a platform during the tone led to avoidance of the footshock, but it also meant giving up access to the saccharin lever (Fig. 1a).

### Acquisition

Males acquired avoidance faster than females. During the tone, males spent more time on the platform than females on conditioning days 1–4 (C1–C4; Fig. 1b). During the inter-trial interval (ITI), males spent more time on the platform on C1–C3 (Fig. 1c). Females approached the reward more in early conditioning: they pressed the lever more than males during the tone on C2–C3 (Fig. 1f) and during the ITI on C1–C3 (Fig. 1g). Late in conditioning, these ITI differences reversed: on C9, females spent more time on the platform and males pressed more (Fig. 1c,g). By C10, both sexes showed the same high level of tone-evoked avoidance. Both also showed the pattern expected of a learned approach–avoidance conflict: little pressing during the tone and more pressing between tones (Fig. 1b,c,f,g). Freezing to the tone and during the ITI did not differ between sexes at any point in conditioning (Fig. 1j,k).

### Extinction

Mice then went through four extinction sessions (E1–E4), in which the tone was presented without shock and all other contingencies stayed the same. Females avoided more persistently than males. They spent more time on the platform during the tone in all four sessions as compared to males (Fig. 1d). Platform time during the ITI differed only on E3 (Fig. 1e). Females also pressed the lever less than males during both the tone and the ITI in every session (Fig. 1h,i). Tone-evoked freezing did not differ by sex (Fig. 1l), while ITI freezing was higher in females on E2–E4 (Fig. 1m). Heat maps showed similar patterns of reward- and platform-zone occupancy across sexes; however, platform occupancy declined more markedly from conditioning to extinction in males (87% to 46%) than in females (97% to 79%) (Fig. 1n).

Together, these results indicate that female mice acquire platform-mediated avoidance more gradually but maintain avoidance more persistently during extinction. These differences were specific to extinction, as males and females exhibited comparable PMA responses by the final day of conditioning. Moreover, because freezing during conditioning did not differ between sexes, these findings suggest sex-specific strategies for resolving the conflict between threat avoidance and reward pursuit rather than differences in conditioned fear itself.

To determine whether cocaine exposure alters learned approach–avoidance behavior, separate cohorts of male and female mice underwent PMA conditioning, followed by five daily injections of cocaine (20 mg/kg, i.p.) or saline, and five drug-free days (Fig. 2a). Mice were then tested during four shock-free tone presentations to assess the expression of previously learned avoidance under extinction conditions. Before cocaine administration, both sexes acquired PMA responses similarly, with no detectable pre-existing differences between treatment groups (Fig. 2b,c,f,g). Cocaine exposure did not alter nondrug reward-directed approach: cocaine- and saline-treated mice exhibited comparable saccharin-reinforced lever pressing during tone presentations and the ITI (Fig. 2d,e,h,i). These findings indicate that cocaine exposure did not detectably affect reward-directed approach during the initial shock-free session.

### Cocaine exposure reduces tone-evoked platform occupancy during initial PMA extinction testing

We next examined conditioned avoidance behavior and freezing during the initial shock-free trials. Before drug exposure, all groups displayed comparable conditioned avoidance, approach, and freezing during PMA, indicating similar baseline behavioral responses before cocaine treatment (Fig. 3b,c,f,g,j,k,n,o). During the first four tone presentations after cocaine exposure and brief withdrawal, platform occupancy was lower in cocaine-treated than saline-treated mice, with a main effect of treatment and no sex-by-treatment interaction. Šídák-corrected within-sex comparisons were significant in males but not females (Fig. 3d,e). Cocaine exposure did not significantly alter platform occupancy during the ITI or freezing during tone or ITI periods (Fig. 3h,l,p and 3i,m,q).

### Cocaine does not alter footshock sensitivity

To determine whether cocaine-associated changes in avoidance behavior could be explained by altered sensitivity to footshock, we assessed shock reactivity in cocaine- and saline-treated mice after treatment. Footshock intensity was gradually increased until mice exhibited a retraction of their front paws. Cocaine exposure did not alter the shock intensity required to elicit paw retraction in either males or females (Fig. 4a). Thus, the treatment-associated differences in avoidance behavior are unlikely to reflect altered sensitivity to the aversive stimulus.

### Cocaine exposure increases nucleus accumbens *Fosb* mRNA following PMA

The nucleus accumbens (NAc) integrates reward-related and aversive information and contributes to behavioral selection when reward pursuit conflicts with threat avoidance. As a measure of plasticity within the NAc, we examined NAc *Fosb* mRNA following the four-tone test under shock-free extinction conditions using RNAscope. Cocaine exposure, followed by brief withdrawal, increased the proportion of NAc nuclei expressing *Fosb* mRNA, with a main effect of treatment and no significant sex-by-treatment interaction. The within-sex comparison was significant in males but not females (Fig. 4b,c). We used a probe that detects both the full-length *Fosb* transcript and its truncated *ΔFosb* isoform.

We next examined whether the increase in *Fosb* mRNA was preferentially associated with D1- or D2-expressing MSNs. Cocaine exposure did not significantly alter the percentage of *Fosb*-positive cells coexpressing *Drd1* or *Drd2* (Fig. 4d,e). Across treatment groups, a greater percentage of *Fosb*-positive cells coexpressed *Drd2* in females than in males. Together, these findings indicate an increased *Fosb* mRNA expression in NAc following cocaine exposure and brief withdrawal without evidence of preferential association with either D1- or D2-expressing MSNs.

## Discussion

Adaptive behavior requires balancing the pursuit of reward against the avoidance of harm, and this balance is disrupted in cocaine use disorder. Individuals with substance use disorders may continue to pursue rewarding outcomes despite adverse consequences, suggesting that drug exposure can alter how reward-related and threat-related information guides behavioral decisions [1]. However, whether cocaine exposure changes avoidance responses established before drug exposure remains poorly understood. In the present study, we used PMA to examine how cocaine exposure affects the expression of previously learned avoidance in male and female mice. During the initial shock-free session, cocaine exposure was associated with reduced tone-evoked platform occupancy, with a significant within-sex comparison in males but not females; however, the sex-by-treatment interaction was not significant. Cocaine did not detectably alter reward-directed approach, intertrial behavior, or conditioned freezing. The behavioral findings were accompanied by increased NAc *Fosb* mRNA in males but not females, however, the treatment effect also did not significantly interact with sex. In a separate drug-naïve cohort, we identified sex differences in the persistence of previously learned avoidance during extinction. Together, these findings suggest that post-conditioning cocaine exposure and brief withdrawal alters the expression of established avoidance behavior which is accompanied by changes in NAc *Fosb* mRNA levels, while highlighting the importance of considering baseline behavioral differences.

An important feature of our study is that animals acquired the avoidance response before cocaine exposure. This design allowed us to examine the effects of cocaine on the expression of an established avoidance response, rather than on avoidance learning itself. During the initial shock-free session, cocaine-treated mice spent less time on the platform during conditioned threat-cue presentations than saline-treated mice. The treatment effect was significant in the overall analysis, and the within-sex post hoc comparison was significant in males but not females; however, the sex-by-treatment interaction was not significant. Platform occupancy during intertrial intervals and conditioned freezing remained unchanged. Furthermore, cocaine did not alter the footshock intensity required to elicit paw retraction in either sex, suggesting that the observed reduction in platform occupancy was not attributable to a general change in sensitivity to the aversive stimulus. These findings are consistent with an effect of cocaine on the expression of previously learned avoidance during threat-cue presentation. However, because unreinforced tone presentations can initiate extinction learning from the first trial, the current design cannot fully distinguish reduced expression of the established avoidance response from altered early extinction learning.

Cocaine exposure did not detectably alter saccharin-reinforced lever pressing in either sex during the initial shock-free session. Thus, the reduction in platform occupancy was not accompanied by a detectable increase in reward-directed responding. This distinction is important because PMA requires animals to balance two conflicting behaviors: occupying the platform to avoid the predicted threat and leaving the platform to access the saccharin reward. Because platform occupancy physically prevents access to the lever, these behavioral measures are inherently interdependent. A reduction in avoidance therefore does not necessarily indicate an increase in reward motivation. Instead, our findings suggest that cocaine reduces the expression of an established avoidance response without producing a corresponding detectable change in appetitive responding.

Our analysis of drug-naïve animals also revealed sex differences in the persistence of learned avoidance. Although males and females ultimately acquired comparable conditioned avoidance responses, females maintained platform occupancy more persistently during subsequent shock-free sessions, whereas males showed a greater decline in avoidance. These differences were not accompanied by differences in tone-evoked conditioned freezing, suggesting that males and females may adopt different behavioral strategies when resolving the conflict between reward pursuit and threat avoidance, rather than differing in their overall conditioned defensive responses. These baseline differences are important to consider when interpreting the effects of cocaine, as pre-existing behavioral strategies may influence how drug exposure affects responses to previously learned threats. They also highlight the value of characterizing baseline behavior in both sexes when studying drug-induced changes in approach–avoidance conflict.

The NAc is well positioned to contribute to this behavioral process because it integrates reward-related and aversive information and helps regulate behavioral selection [16–20]. We therefore examined NAc *Fosb* mRNA expression following the initial shock-free extinction session. Cocaine exposure followed by brief withdrawal increased the proportion of NAc nuclei expressing *Fosb* mRNA, with a main effect of treatment and no significant sex-by-treatment interaction. The within-sex comparison was significant in males but not females. This finding is consistent with previous work implicating the NAc in cocaine-induced molecular adaptations and in the regulation of approach–avoidance behavior [16–20, 23, 29]. Repeated cocaine exposure is known to increase ΔFOSB protein in the NAc [23], although this is distinct from the *Fosb* mRNA measured here. Importantly, our RNAscope experiments detected the mRNAs encoding both proteins; a key follow up would be to study the involvement of FOSB or ΔFOSB protein in this phenomenon. In addition, because tissue was collected following the behavioral session, the observed difference could reflect cocaine exposure, the extinction test, or an interaction between the two. Thus, the increase in *Fosb* mRNA represents a molecular correlate of the behavioral findings, but its functional contribution remains to be determined.

Given that the majority of NAc MSNs express either dopamine D1 or D2 receptors, we next examined whether the cocaine-associated increase in *Fosb* mRNA was preferentially associated with either MSN subtype. We did not detect significant changes in *Fosb* mRNA expression within either D1- or D2-expressing MSNs. Therefore, our findings do not provide evidence for selective association with either population. Future studies using cell-type-specific manipulations of *Fosb* in the NAc will be important for determining whether this molecular response contributes to cocaine-induced changes in avoidance behavior.

Several limitations should be considered. First, the cocaine-exposure experiment included a single shock-free extinction session. Although examining the initial tone presentations provides an opportunity to assess the expression of conditioned avoidance, unreinforced tone presentations can initiate extinction processes from the first trial. Thus, we cannot completely distinguish the expression of the established avoidance response from the earliest stages of extinction learning. Second, because platform occupancy prevents access to the saccharin lever, avoidance and reward-directed approach are behaviorally interdependent in this task. Third, we used experimenter-administered cocaine at a single dose and examined behavior following a relatively brief drug-free period. These conditions do not fully capture the adaptations associated with voluntary cocaine intake or prolonged abstinence. Finally, estrous stage was not incorporated into the experimental design and may contribute to variability in female behavior.

In summary, cocaine exposure following avoidance conditioning was associated with reduced cue-evoked platform occupancy during the initial shock-free session, without detectably altering reward-directed approach, conditioned freezing, or footshock sensitivity. The within-sex post hoc comparison was significant in males but not females, although the sex-by-treatment interaction was not significant. The behavioral findings were accompanied by increased NAc *Fosb* mRNA levels, for which the treatment effect also did not significantly interact with sex; its functional contribution is an important focus of current research. Together with the sex differences in baseline avoidance persistence observed in drug-naïve animals, these findings highlight the importance of considering sex and pre-existing behavioral strategies when investigating how cocaine exposure alters responses to previously learned threats.

